# Higher Accuracy Achieved on Sketch Recognition

**DOI:** 10.64898/2026.12.18.775217

**Authors:** Yin zhou, zhijun li, jiyong hua

## Abstract

Hand-drawn sketches are abstract visual data primarily consisting of line contours, lacking information such as texture and color. They exhibit significant intra-class variation and have a pronounced domain shift from natural images. When directly applied to sketch recognition, existing image recognition algorithms do not achieve high accuracy. This paper proposes a novel sketch recognition architecture that utilizes ImageNet and achieves high Top-1 accuracy on sketch recognition tasks through fine-tuning via transfer learning. The study finds that ResNet has certain advantages in sketch recognition, but the network architecture is complex and computationally intensive. Sketch-A-Net is the first sketch recognition algorithm to surpass human performance, achieving a recognition accuracy of 78%. By combining the strengths of ResNet and the Sketch-A-Net algorithm, we have designed a novel ResNet that achieves a Top-1 accuracy of over 89% on the sketch dataset.

## 1. Introduction

There exists a significant gap between sketch recognition and image recognition. Sketches primarily abstractly depict the outline of the target, lacking color and texture information. In contrast, each pixel in an image carries distinct color and arrangement position information. The differences and combinations between pixels form the target structural information hidden within the image. Sketches, drawn by hand, are more casual and influenced by the drawer’s understanding and drawing skills, resulting in a more abstract outcome compared to the edge map obtained from the target in the image. Image recognition compares different deformations of the same target caused by angle, rotation, and occlusion. Sketch recognition, on the other hand, involves not only classifying sketches but also assigning them to the corresponding category of targets in the image. Relatively speaking, the lines, strokes, and thickness of lines in sketches are less important. Studies have found that similar categories that are mutually inclusive, poor sketch quality, and poor recognition ability are three reasons for poor sketch recognition [1]. To accurately recognize sketches, Eitz et al. from TU-Berlin proposed the TU-Berlin sketch dataset [2], which contains a total of 20,000 sketches evenly distributed across 250 categories, with approximately 80 sketches per category. They conducted recognition attempts on this dataset, achieving a machine recognition rate of 56%, which is far lower than the human recognition rate of 73%. In 2015, Yu Qian et al. from the University of Mary, London, improved the sketch recognition rate to 74.9% in their paper “sketch-a-Net that Beats Humans”, surpassing human recognition rates. They believe that adopting three strategies can help improve sketch recognition rates: large convolution kernels, non-normalization, and Bayesian fusion. When dealing with very sparse sketches, using a large convolution kernel of 15×15 can save convolution time and include more contour pixels. This is desirable because small convolution kernels can extract subtle features. However, sketches do not have these small feature items.

In the process of studying algorithms suitable for sketch recognition, we conducted experiments on eight pre-trained networks, including Googlenet[3], Inception-V3[4], resnet18[5], resnet50[5], squeezenet[6], vgg16[7], vgg19[7], and AlexNet[8], with samples of different classification numbers. We found that on the sketch database, resnet18 and Inception-V3 performed better, with resnet18 showing particularly outstanding results. The pre-trained resnet18 has 70 layers and 11.7M parameters, using BasicBlock as the basic residual block. Each block contains two shortcuts: one performs identity mapping, directly adding the input to the output branch; the other performs dimensional matching, using 1×1 convolution and BN for dimensional alignment. For sketch recognition, detailed texture features do not need to be collected, and residual feature learning and dimensional alignment can be directly completed by parallel branches. Based on this idea, we discarded the identity mapping in BasicBlock of resnet18 and only retained projection mapping. After this processing, the total number of training parameters decreased to 5M, and the number of layers decreased to 35. Drawing on the idea of Sketch-A-Net, we also adopted a large convolution kernel of 15×15, but retained normalization processing and did not use Bayesian fusion. The larger convolution kernel and stride reduced the spatial dimensions that subsequent layers need to process, significantly reducing computational complexity. The large convolution kernel can also provide a larger input receptive field with the same number of parameters, thereby capturing global information of the image faster and more effectively. Our algorithm achieved a TOP-1 accuracy of 89.22% on the same sketch database, with a training time reduction of 20%.

## 2. Related Work

Sketch recognition does not have a dedicated neural network architecture and typically relies on transfer learning from typical networks. Classic neural network models represent the accumulated wisdom of researchers over decades and the evolutionary crystallization of human intelligence in the field of artificial intelligence. When addressing sketch recognition, we also propose our own sketch recognition algorithm based on classic neural networks, integrating different algorithmic ideas through techniques such as transfer learning and fine-tuning.

### (1) The recognition process of sketches

In recent years, research on sketches has flourished, covering a wide range of topics, including sketch recognition [2,1,16], sketch-based image retrieval [9,10], sketch-based shape

[11] or 3D model retrieval [12], and forensic sketch analysis [13,14]. (i) Sketches are highly symbolic and abstract. (ii) Due to their freehand drawing nature, the same object can be depicted in completely different styles, resulting in varying degrees of abstraction and deformation in sketches. (iii) Sketches lack visual cues.

### (2) Excellent performance of CNN

Typical pre-trained CNN models have achieved excellent performance in image classification. We applied typical pre-trained models, including AlexNet[8], Googlenet[3], Inception-V3[4], resnet18[5], resnet50[5], squeezenet[6], vgg16[7], and vgg19[7], to sketch recognition. Classification experiments were conducted on the draw of Things[15] database, covering 5, 20, 40, 60, 120, and 253 categories, respectively, with 30 training epochs for each. The table below presents the highest training accuracy statistics from the experiments:

**Table 1.** Statistics of recognition accuracy on 8 classic algorithms.

| Model | 5 | 20 | 40 | 60 | 120 | 253 |
|---|---|---|---|---|---|---|
| AlexNet | 62% | 78% | 100% | 100% | 86% | 30% |
| Googlenet | 86% | 97% | 82% | 86% | 58% | 27% |
| Inception-V3 | 100% | 100% | 100% | 100% | 100% | 100% |
| resnet18 | 100% | 100% | 100% | 100% | 100% | 100% |
| resnet50 | 100% | 100% | 100% | 100% | 100% | 100% |
| squeezenet | 98% | 37% | 41% | 40% | 29% | 6% |
| vgg16 | 39% | 58% | 93% | 98% | 92% | 96% |
| vgg19 | 62% | 57% | 92% | 84% | 83% | 3% |

The Draw of Things database [15] was chosen because the sketches in this dataset are purely hand-drawn, and the classification performance on most pre-trained models is not satisfactory. The choice of six categories was made after discovering that in classification experiments with fewer than 250 categories, various existing models can maintain a high accuracy rate stably. It was also intended to be similar to the number of categories in the TU-Berlin database, which has 250 categories, so the maximum number of categories chosen was 253. The experimental results showed that the sketch recognition performance was best on the Inception-V3, resnet18, and resnet50 models. Generally, the training accuracy stabilizes at 100% after about 10 rounds of training. In the development of new models, considering training speed and computational load, our research focus was placed on resnet18. Through modifications to it, a new model was obtained.

Below are the training process charts for ResNet18 in classification tasks with 5, 20, 40, 60, 120, and 253 classes:

**Fig 1.**
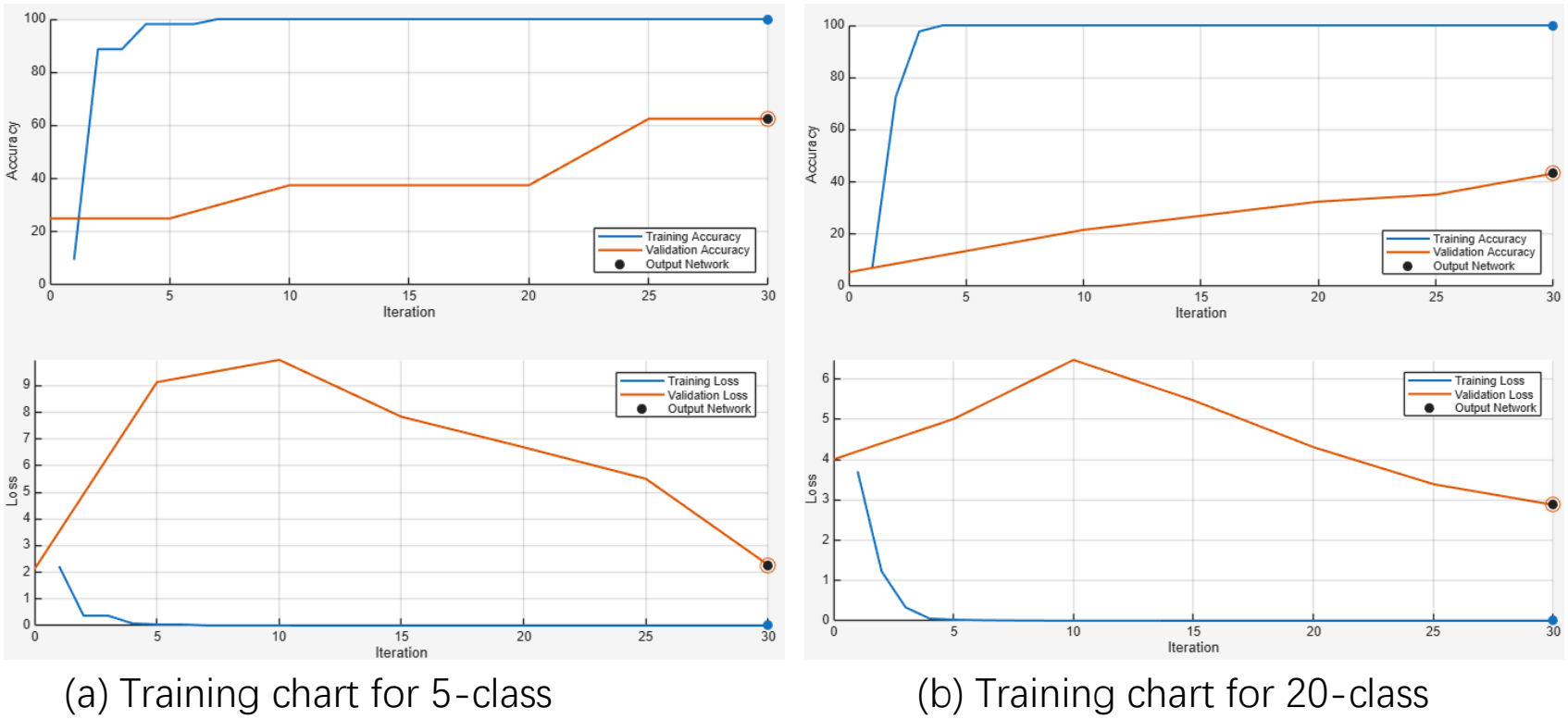
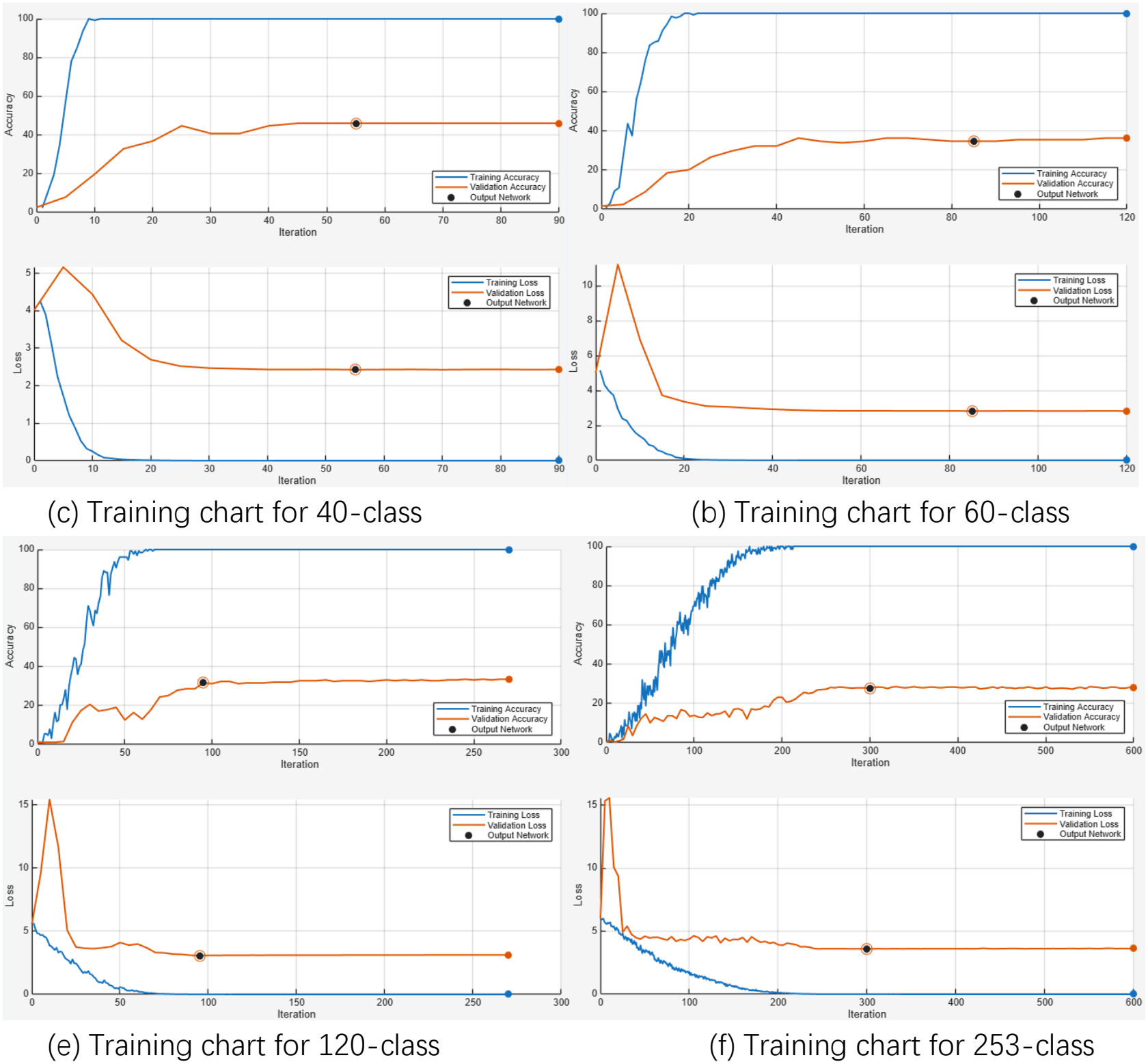
Different classification results on Resnet18

### (3) Progress in sketch recognition

In early literature [2], the sketch recognition rate could only achieve an accuracy of 56%, which is lower than the widely accepted human recognition rate of 73%. Literature [11] proposes a sketch classification method based on Fisher vectors. According to a new evaluation benchmark, the recognition rate approaches human-level performance, reaching 71%. Literature [17] learns to recognize 3D shapes from the rendered views of 2D images, generates multi-view descriptors on a new convolutional architecture, and applies them to hand-drawn sketch recognition, achieving a recognition rate similar to human recognition accuracy. Literature [16] is based on the VGG network architecture, expands the first convolutional kernel to 15×15, removes normalization processing, and outputs classification results using Bayesian fusion. On the BU-Berlin database, it achieves a recognition accuracy of over 78%, marking the first algorithm to surpass human recognition rates. Literature [18] proposes a hybrid graph neural network architecture called SketchGraphNet. By combining local message passing and an efficient global attention mechanism, it directly models sketches as structured graphs without relying on position or structure encoding. On the SketchGraph sketch database, it achieves a Top-1 accuracy of 83.62%.

### (4) Ideas for improving existing algorithms

Despite significant progress in sketch recognition, the accuracy remains low compared to image recognition. This is because neural network models based on images, when applied to sketch recognition, do not align with the characteristics of sketches. In image recognition, what is eliminated are differences caused by angle, rotation, and occlusion of the same object. Sketch recognition, on the other hand, refers to a target in the image and aims not only to correctly classify the sketch but also to categorize the sketch into the same class as the target. For residual networks that perform well in sketch recognition, literature [19] proposes the SketchGraphNet hybrid graph neural network architecture. By combining local message passing and a memory-efficient global attention mechanism, it directly models sketches as structured graphs without relying on auxiliary positional or structural encoding. Literature [20] attributes the success of residual models in sketch recognition to various factors. The main points are as follows: a larger receptive field, which captures more information from each pixel in the image; separation of localization and classification; higher-level computational efficiency; an efficient encoding scheme with low-complexity arithmetic operations; and deeper feature extraction in the network. Literature [21] discusses the open issues of residual learning, arguing that it can also be effective beyond ImageNet and that there are still some problems to be solved before it can be applied to more complex problems. Literature [22] believes that deep residual learning in image recognition has the characteristics of high computational efficiency, higher accuracy, and is suitable for sparse data representation. Drawing on these research results from literature on residual networks, we have made two improvements to ResNet18 from the perspective of improving computational efficiency while maintaining recognition accuracy: (i) increasing the convolution kernel size. (ii) removing identity mappings. Based on these improvements, we designed our own sketch recognition algorithm and achieved good experimental results on a sketch database.

## 3. Our algorithm

Sketches are the most concise means of depicting targets, and their drawing methods vary from person to person. Human recognition of sketches is also not highly accurate. The reason lies in the lack of texture and color information in sketches, with significant intra-class variations and unclear inter-class differences. There are no distinct stroke features in sketches. Stage 2 in the ResNet18 extracts low-level edge and line features from images, responsible for learning edge, stroke, and local contour primitives on a 56×56 high-resolution feature map. For sketches, there is no need for residual refinement of low-level edge features. The coarse features output by maxpool at each layer are directly fed into res3a for downsampling. Although this may lose subtle geometric information such as fine strokes and corners at the shallow level, it brings four benefits: reduced BaicBlock parameter count, FLOPs computation, and gradient propagation angles.

### (1) Reduction in the number of BasicBlock parameters

The BasicBlock has two layers with 64 channels. The convolution parameters are K×K×C_in_×C_out_, and the convolution for each layer is 3×3×64×64.

Number of parameters for two layers:

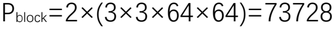

So, the total number of parameters for res2a and res2b is:

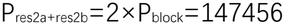

If we remove res3a, res3b, res4a, res4b, res5a, and res5b together, the total number of parameters removed is:

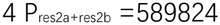

The number of parameters saved can reach 580,000, which means the training time saved is considerable.

### (2) Floating-point operations (FLOPs)

The feature map has a height and width of 56, and 64 channels. The FLOPs for a single 3×3 convolution are:

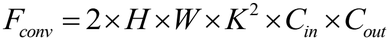

A BasicBlock has two 3×3 convolutions, with a floating-point computation amount of:

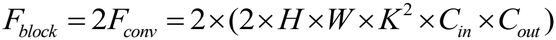

Where H=56, W=56, K=3, and C=64, so:

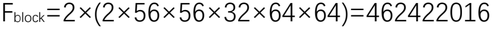

By removing 4 blocks simultaneously, the saved floating-point computation amount is reduced to:

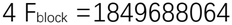

The floating-point operations in network forward computation have been reduced by 1.8 billion times, resulting in decreased latency and significantly reduced memory usage.

### (3) Reduction in gradient propagation angle

If the loss function is **ℒ**, the gradient chain of the original neural network is:

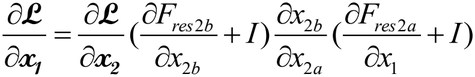

Where I is the identity matrix.

If we remove res2a and res2b and ***x***_***1***_ directly input res3a, the gradient chain becomes:

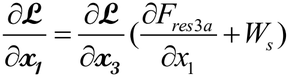

During the training process, if two rounds of partial derivative calculations are omitted in the computation of backpropagation, the training speed will be accelerated.

### (4) Accelerate convergence of loss function

After removing shortcut(x)=x, the loss function approaches 0 more quickly. In ResNet18, the output y is composed of the conduction function F(x) and shortcut(x). Shortcut(x) includes two types: identity mapping and projection mapping.

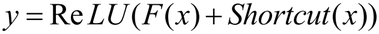

among which,

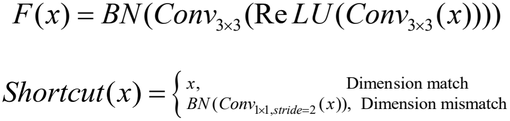

Loss function **ℒ**, with gradient chain derivation:

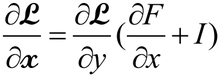

Where I is the identity matrix, if the gradient has a direct path +I, then the gradient will remain non-zero and will not disappear.

After removing the direct path

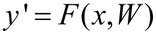

The gradient is:

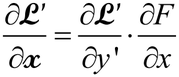

There are no more direct terms of matrix I.

If the input x and the true value *y*_*gt*_ almost satisfy:

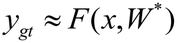

Among them, *W* * is the optimal parameter.

If the amplitude of the input x is large, such as in a sketch, the direct path shortcut(x)=x becomes a disturbance term, leading to the output deviating from the true value.

Optimal objective of the original residual block:

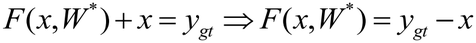

What the neural network model needs to learn is *y*_*gt*_ − *x*, after removing shortcut(x)=x,

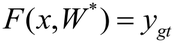

In the sketch, the input x is unrelated to the true value and sometimes even interferes with it. After removing the shortcut function (x)=x, the fitting objective becomes simpler.

If the loss function is MSE:

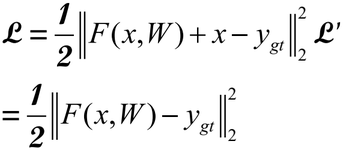

If the initial weight is close to 0:

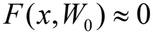

then

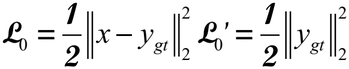

If:

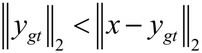

So, the loss is:

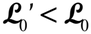

During the backpropagation process of neural networks, only the mapping to needs to be learned, the gradient optimization surface is simple, the loss function value can decrease rapidly, and the training time is shorter.

### (4) Experiments

#### (1) Database

The TU-Berlin database [3] comprises a total of 20,000 hand-drawn sketches, with 80 sketches in each category, drawn by 1,350 crowd-sourcing participants. The image format is SVG vector graphics, which we converted to JPG format with dimensions of 224×224×3. The characteristics of this database are sparse lines, significant variations in sketch styles, and the absence of reference photographs.

**Fig 2.**
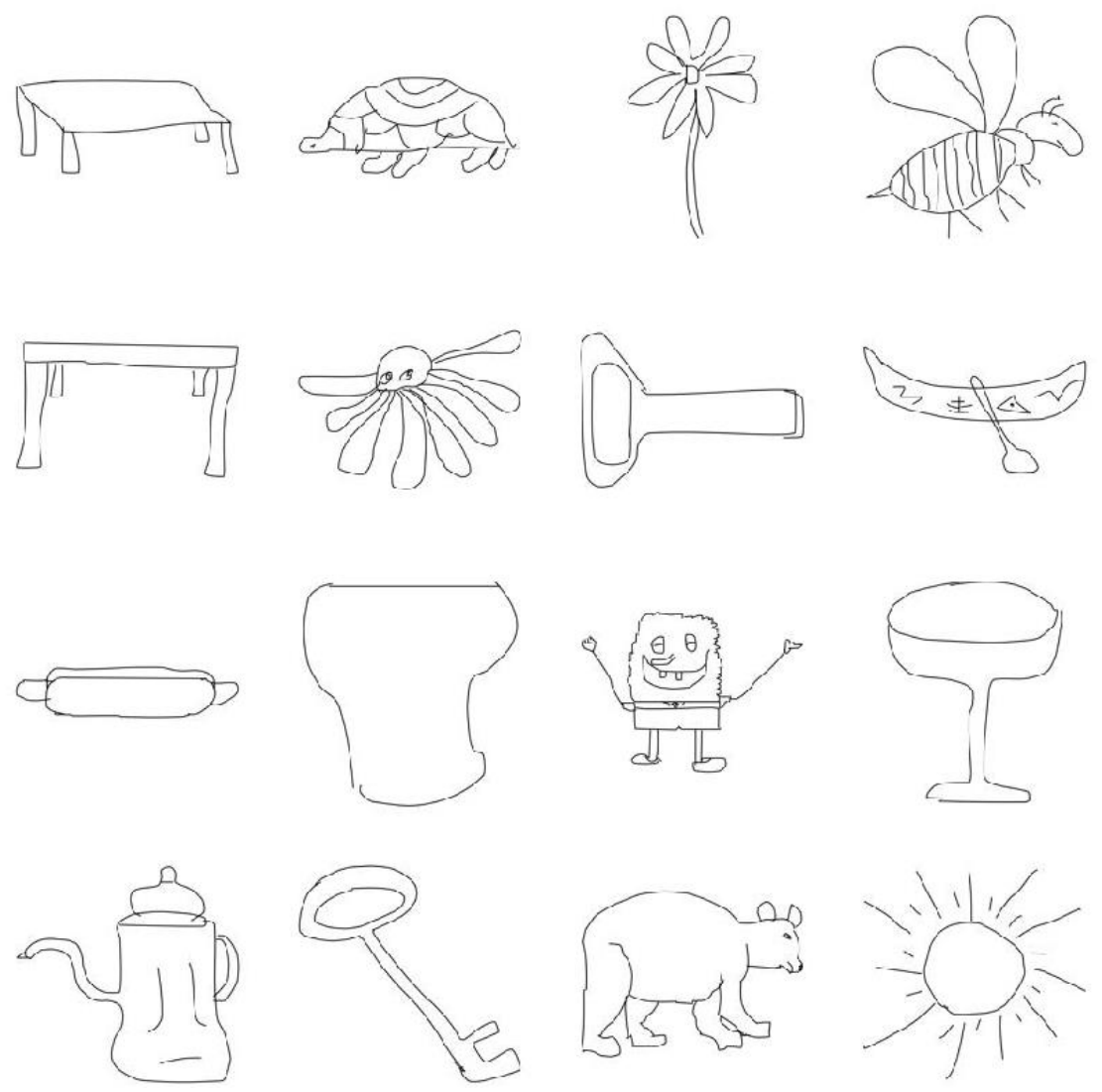
TU-Berlin sketch samples

#### (2) Network architecture

The number of convolutions for Conv1 is 64, and the kernel size is 15×15. There are a total of three projection transformation stages between the input and output segments. The input segment consists of a convolution layer, a batch normalization layer, a linear unit layer, and a pooling layer, which quickly extracts 64 features from the input sketch. Each projection stage is divided into two parallel paths, with the left path used for feature extraction and the right path for dimensional alignment. The first projection transformation extracts 128 features from the 64 feature maps in the input segment. The second projection stage increases the number to 256, and the third projection stage further boosts it to 512. The output segment selects 250 output values through global average pooling.

**Fig 3.**
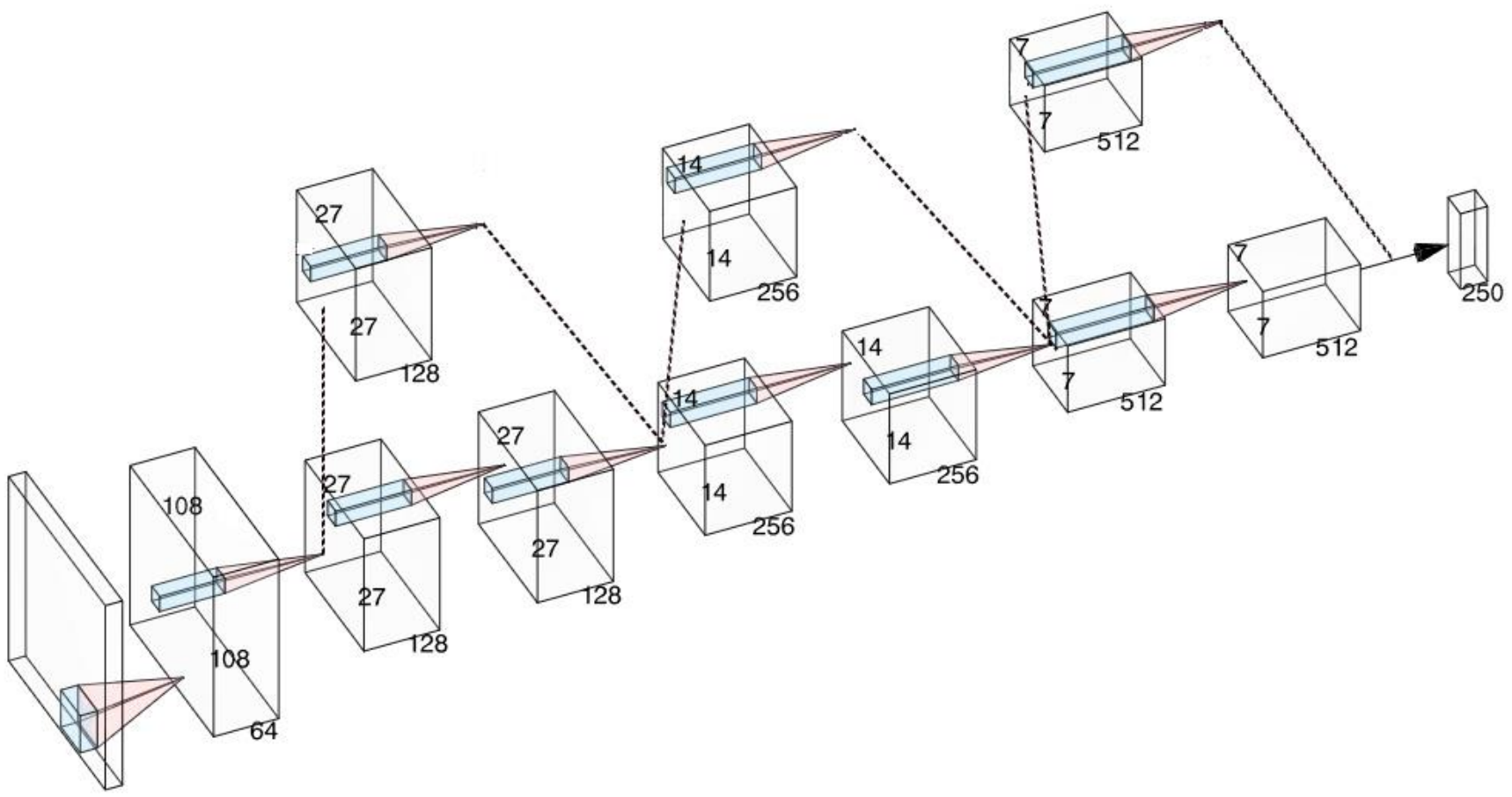
Neural network architecture

#### (3) Training parameter setting

The training optimizer is set to Adaptive Moment Estimation, which ensures relatively stable convergence and is a commonly used option in classification tasks. To monitor overfitting, a validation set named imdsValidation is specified to observe the algorithm’s generalization performance. The validation metrics are calculated every 5 iterations of training. A training progress window pops up to observe the training accuracy, validation accuracy, training loss, and validation loss in real time. The monitoring metric is TOP-1 accuracy, which serves as the classification accuracy. Detailed training logs are displayed in the command line window, including the number of iterations, training accuracy, validation accuracy, training loss, and learning rate.

#### (4) Experimental results

**Fig 4.**
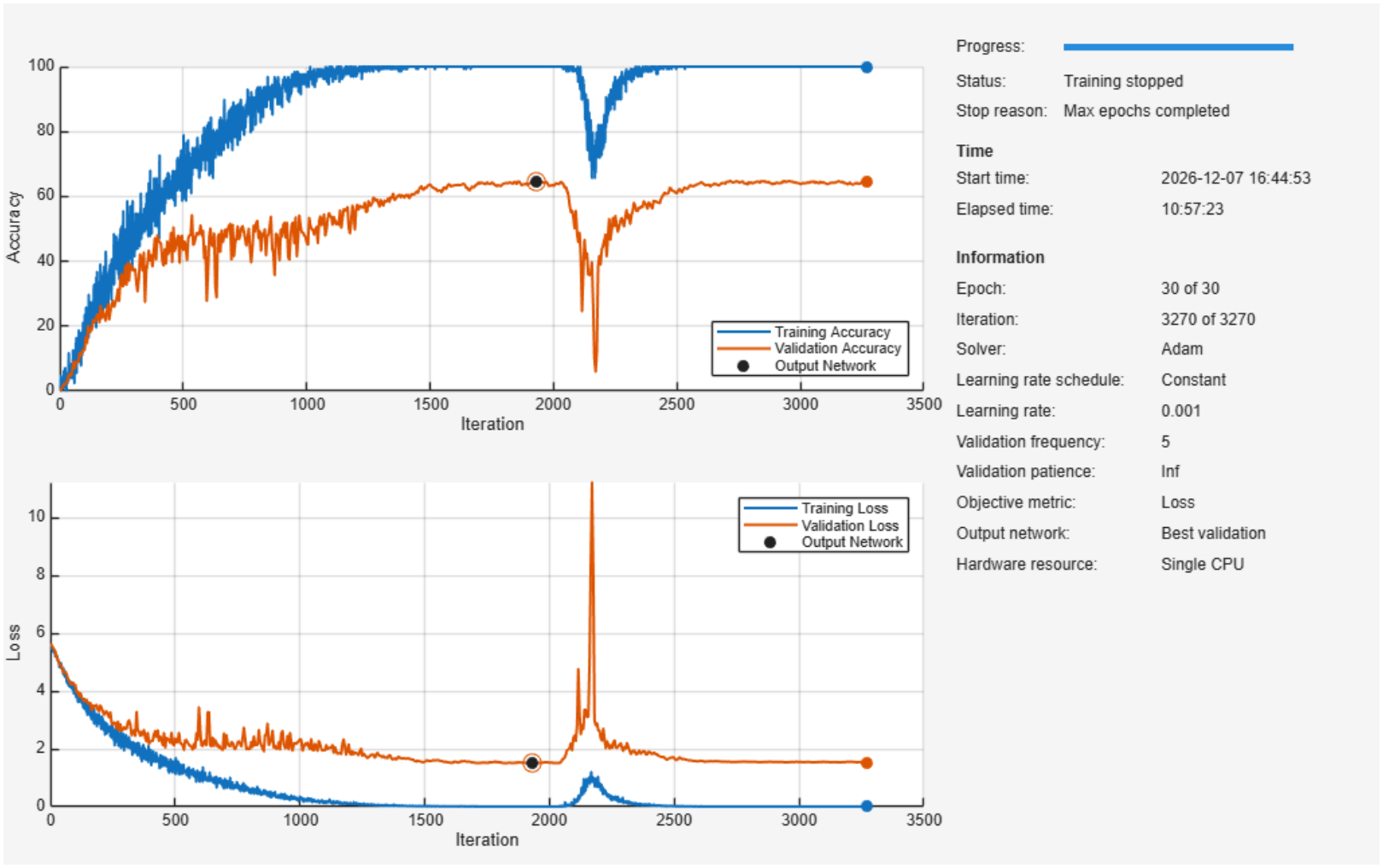
Training diagram of 250-class on TU-Berlin

The model is based on the Adam optimizer with a fixed learning rate of 0.001 and is trained for a total of 30 epochs. In the first 10 epochs, the number of iterations is around 1090, the training loss decreases rapidly, and the training Top-1 accuracy increases quickly. The network quickly learns sketch contours and shape features, and the validation set accuracy increases simultaneously, indicating that the features learned by the model possess a certain generalization ability. In the 10th to 22nd epochs, the training accuracy is relatively stable, and the loss convergence slows down. Afterwards, the training accuracy continues to slowly increase or even approaches saturation, while the validation set accuracy no longer improves. At around 2000 iterations, there is a sudden drop in validation accuracy and a significant increase in validation loss. Subsequently, the training process gradually recovers, and the validation metrics slowly rise and stabilize. The training ultimately fits the training samples, but the validation accuracy remains at a low level, indicating that the model has significant overfitting. The results show that training with a fixed learning rate alone can achieve high accuracy, but the model’s generalization ability is limited and can be further improved.

The trained model was tested on the TU-Berlin database for classification experiments, achieving a TOP-1 accuracy rate that surpassed existing sketch recognition algorithms, yielding promising results with an accuracy rate nearing 90%.

**Table 2.** Comparison of classification accuracy of different algorithms.

| **Models** | **Accuracy** |
|---|---|
| HOG-SVM | 56% |
| Ensemble | 61.5% |
| MKL-SVM | 65.8% |
| FV-SP | 68.9% |
| AlexNet-SVM | 67.1% |
| AlexNet-Sketch | 68.6% |
| LeNet | 55.2% |
| SN1.0 | 74.9% |
| Sketch-A-Net | 77.95% |
| SketchGraph | 83.62% |
| **Our Model** | **89.22%** |
| Humans | 73.1% |

## 5. Summary and Outlook

Based on the residual network architecture, we designed a sketch recognition algorithm that reduces training parameters, decreases computational load, conserves storage space, and achieves ideal recognition results. Compared with typical sketch recognition algorithms, our approach utilizes the common sparse properties between residuals and sketches, and by increasing the size of convolution kernels, it improves recognition accuracy. Both theoretical analysis and experimental results demonstrate the effectiveness of the algorithm improvement. In future research, we will further explore the recognition performance of the algorithm on different sketch databases, seek more comprehensive sketch recognition algorithms, and especially investigate the universality and robustness of the algorithm in sketch classification applications with more than 1000 categories.

## Acknowledges

The research presented in this paper is funded by the National Fund Project BJA190095. The relevant programs and format conversion tools can be downloaded from the following link: huajizhao2019/sketch-recognition-accuracy: we achieve a good result on sketch recognition

